# A diploid genome assembly and whole-genome sequencing of a 537-strong diversity panel for drug-type cannabis (*Cannabis sativa* L.)

**DOI:** 10.64898/2026.12.04.771363

**Authors:** Kaichi Huang, Mojtaba Jahani, Bercovich Natalia, Ingrid Giles, Dan Bock, Ji Wang, Cassandra Elphinstone, José Miguel Lazaro-Guevara, Chris Grassa, Keegan Leckie, José Celedon, Loren H. Rieseberg, Marco Todesco

**Affiliations:** School of Ecology, Sun Yat-sen University, Shenzhen, China; Department of Botany and Biodiversity Research Centre, University of British Columbia, Vancouver, British Columbia, Canada; Aurora Cannabis Inc, Breeding and Genetics Department, 1590 Galbraith Rd, Comox, BC V9M 4A1, Canada; School of Environment and Science, Griffith University, Nathan, Queensland, Australia; Key Laboratory for Bio-resource and Eco-environment of Ministry of Education, College of Life Sciences, Sichuan University, Chengdu, China; Michael Smith Laboratories, University of British Columbia, Vancouver, British Columbia, Canada; Natural History Museum, University of Oslo, Oslo, Norway; Division of Medical Genetics, McGill University Health Centre, Montreal, Canada; Division of Experimental Medicine, McGill University, Montréal, Canada; Department of Biology, University of British Columbia, Kelowna, British Columbia, Canada

## Abstract

*Cannabis sativa* L. is a crop of immense economic and pharmacological importance, valued for its fiber, seed, and secondary metabolites production. Whole-genome sequencing data can accelerate breeding and genomic selection, and the identification of genes controlling chemical biosynthesis, stress tolerance, and agronomic characteristics. To investigate genetic diversity and productivity-related characteristics, we re-sequenced 537 diverse drug-type cannabis accessions representing different chemotypes, and generated a new chromosome-level, haplotype-resolved genome assembly of a female cannabis genotype, MK Ultra. The assembly has a contig N50 of 5.34 Mbp and a scaffold N50 of 78.59 Mbp, with over 95.4% of the genome anchored onto 10 pseudo-molecules. Whole-genome re-sequencing of the 537 cannabis accessions produced over 14.6 Tb of paired-end short read data, resulting in an average sequencing depth of 33.3× and a mean mapping rate of 95.3%. Following variant calling and quality filtration, we identified a total of 8.35 million single-nucleotide polymorphisms. This integrated genomic resource of a high-quality reference genome with a large variant dataset significantly enriches the genomic resources for *C. sativa*, providing an important foundation for understanding cannabis genomic diversity, determining the genetic architecture of agronomically and commercially relevant traits in this species, and enabling genomics-assisted breeding for cannabis.

## Background & Summary

Cannabis (*Cannabis sativa* L.) is one of the oldest cultivated crops, and has been grown as a source of fibres, oil, and food, as well as for its medicinal properties and recreational use^1–3^. The species is native or naturalised across most of Eurasia, with the earliest archaeobotanical and palynological evidence for cultivation and fibre processing found in East China, starting approximately 5,500-5,000 years ago^4,5^. While cannabis was probably initially cultivated mainly as a source of fibre and seed, evidence supports its use for ritual smoking dating from at least 2,500 years ago^3^. Despite this long history of use and cultivation, cannabis was illegal across much of the world for most of the 20th century, due to the psychoactive effects of some of the specialized metabolites it produces, cannabinoids. Relaxation of legal controls over cannabis production and consumption in several countries in the past two decades has resulted in increased interest and investment in cannabis cultivation and research. This resurgence of cannabis has highlighted the impact that prohibition had on this crop, including the lack of modern genetic and breeding resources. In the past few years, this situation has partially improved, with the publication of multiple high-quality genome assemblies for cannabis^6–9^, as well as analyses of genetic diversity in this species^10–12^. However, a comprehensive resource providing dense genotypic information for drug-type cannabis is still missing.

Here we present high-coverage whole-genome sequencing data for a collection of 537 female, drug-type cannabis genotypes, constituting the cannabis diversity (CanD) panel. Genotypes in the CanD panel were selected to maximize diversity within the cultivated drug-type germplasm based on pedigree and collection records and preliminary low-density genotyping information, and represent three general categories in approximately equal proportions: contemporary production lines, legacy cannabis cultivars, and “exotic” germplasm of more varied origin. The CanD panel was designed to predominantly represent Type I, or THC-dominant, chemotypes; that is, lines in which the main cannabinoid produced is Delta-9-tetrahydrocannabinol (THC, the main psychoactive compound in cannabis); of the 505 genotypes for which chemotype information is available, 447 are Type I lines. However, cannabidiol-dominant (Type III, or CBD-dominant, chemotypes; 19 genotypes) and lines producing both cannabinoids in similar proportions (Type II, or balanced, chemotypes; 39 genotypes) are represented as well (Supplementary Table S1). To facilitate analysis of this data, we also generated a novel, high-quality diploid assembly for a Type I chemotype female clone, MK Ultra, which we used as a reference to generate a variant set of 8,346,014 single-nucleotide polymorphisms (SNPs) for the CanD panel.

This dataset provides a comprehensive compendium of genetic variation in drug-type cannabis, which will expand our knowledge of the diversity in this crop and help us understand its domestication and improvement history. Importantly, it will also serve as a much-needed benchmark to compare cannabis genotypes and hopefully help reduce the current confusion in how cultivars are identified and named^13^. Finally, this dataset enables association mapping efforts in the CanD panel aimed at identifying the genetic determinants of phenotypic traits that are important for cannabis improvement, such as resistance to pathogens^14^, metabolite profiles^15^, plant architecture and development, and tolerance to abiotic stresses.

## Methods

### Plant samples

Clones of MK Ultra, a female drug-type cannabis production cultivar, were grown in indoor facilities at Aurora Cannabis in Vancouver (BC, Canada). Mother plants and clones for 537 female drug-type CanD lines were grown at Aurora Cannabis greenhouse facilities in Comox (BC, Canada). All plants were grown under long-day conditions (18 hours of light, 6 hours of dark) to prevent flowering. To obtain flower tissue for RNA sequencing, clones of MK Ultra were moved to 12 hours of light, 12 hours of dark.

### Genome assembly and annotation

High molecular weight (HMW) DNA was extracted from young etiolated leaves of MK Ultra, collected from stems that were kept in the dark for four days, using a modified CTAB method^16^. A PacBio HiFi sequencing library was prepared and sequenced on a PacBio Sequel II instrument (PacBio, San Diego, CA, USA) at the Centre d’expertise et de services Génome Québec (CES). A Hi-C library was prepared from the same tissue following the protocol detailed in Hirabayashi *et al*.^17^ and sequenced with PE150 reads on an Illumina NovaSeq 6000 instrument at CES.

The HiFi reads were assembled using Hifiasm-0.16.1 (r375)^18^, in combination with Hi-C reads, to generate a pair of haplotype-resolved assemblies. Subsequently, Juicer and 3D-DNA were used to anchor contigs onto chromosomes, followed by manual polishing using Juicebox 1.11.08^19^. For the convenience of future comparisons and usage, the chromosomes were numbered and oriented according to the current reference assembly for *C. sativa* on NCBI, Pink Pepper^7^. BUSCO analyses were performed using the eudicots_odb10 database.

We used the HiFi data to evaluate the genome assemblies as follows. We first aligned the reads back to the phased diploid/dual assembly using Winnowmap v2.03^20^, with a k-mer length of 15. We then relied on the Flagger pipeline v0.3.2^21^ to identify regions that may contain errors. All Flagger steps were implemented using a workflow that does not include variant calling or filtering of alignments, with default settings. Briefly, Flagger first uses Secphase v0.4.3^21^ to re-localize reads that are likely to have been aligned to the incorrect haplotype. Estimates of read coverage obtained from the haplotype-aware alignments are then used to partition the genome into four components: erroneous, falsely duplicated, collapsed, and haploid (i.e., correctly assembled). All genome regions that cannot be assigned to one of these categories are then labelled as ‘unknown’. Because Flagger uses read depth information, it may incorrectly identify assembly regions as problematic. This can occur for regions of the genome that are hard to evaluate, such as rDNA arrays, or when there are other underlying reasons for increased or decreased coverage (e.g., sequencing bias)^21^. We therefore revised the Flagger output based on additional characteristics of the HiFi read alignments. Specifically, after discounting reads that were swapped by Secphase, we labeled as ‘correct’ any genomic interval identified by Flagger as unreliable, but that was spanned by HiFi reads with high mapping quality (MAPQ ≥ 20). Further, we considered as correct any genomic interval that was spanned by reads that also covered, for a minimum length of 1 kb, a segment that was not inferred to be problematic. We then soft-masked the remaining error regions using BEDtools v2.27.1^22^.

Transposable elements and other repetitive sequences were annotated using a *de novo* repeat identification strategy. RepeatModeler v2.0.7^23^ was used to construct species-specific repeat libraries with the LTRStruct pipeline enabled, and the resulting consensus libraries were used by RepeatMasker v4.1.9^24^ to annotate and soft-mask repetitive regions prior to gene annotation. Gene annotation was performed using BRAKER v3.0.6^25^ with combined transcriptomic and protein homology evidence. Publicly available Illumina short-read RNA-seq datasets were downloaded from the NCBI Sequence Read Archive (Supplementary Table S2) and aligned to the reference genomes using STAR v2.7.11b^26^. In addition, we generated long-read Nanopore transcriptome data from RNA extracted from multiple tissues and developmental stages of MK Ultra plants (Supplementary Table S3). Tissue for RNA extraction was collected from young and mature leaves, stems, shoot apices, roots, female flower buds and open flowers, sugar leaves, male flower buds from clones treated with silver thiosulfate (Sigma-Aldrich, Burlington, MA, USA)^27^, and leaves from clones treated with 0.5 mM methyl jasmonate or 1 mM salicylic acid (Sigma-Aldrich). RNA was extracted using TRIzol reagent (young and mature leaves, shoot apices; Invitrogen, Waltham, MA, USA) or PureLink Plant RNA reagent (other tissues; Invitrogen). RNA samples extracted with PureLink underwent further DNAseI treatment (New England Biolabs; Ipswich, MA, USA) and purification using the Monarch Spin RNA cleanup kit (New England Biolabs). Nanopore libraries were prepared using the PCR-cDNA barcoding kit SQK-PCB109 (Oxford Nanopore Technologies; Oxford, UK), loaded on an R9.4.1 flow cell, and sequenced on a MinION Mk1B instrument. Basecalling was performed with the recommended configuration by Oxford Nanopore^28^ that uses Guppy v4.2.2 to convert raw FAST5 data to FASTQ data file. Nanopore cDNA reads were aligned to the MK Ultra genome assembly using minimap2 v2.26^29,30^. The resulting RNA-seq alignments and Viridiplantae protein sequences downloaded from OrthoDB v12 were supplied to BRAKER v3.0.6 as transcript and protein evidence for gene prediction. Soft-masked genome assemblies were used as input for annotation. Annotation completeness was assessed using BUSCO v6.0.0 in protein mode with the eudicotyledons_odb12 lineage dataset. Predicted protein sequences generated by BRAKER3 were used as input, and the proportions of complete, duplicated, fragmented, and missing BUSCO genes were used to evaluate annotation completeness. Putative centromere locations were identified by examining the tandem repeats and/or clusters of transposons across each chromosome using RepeatOBserver^31^.

### Sequencing of the CanD panel

Leaf tissue was collected from the 537 female CanD lines into 96-well plates containing 2 mm glass beads, lyophilized overnight, and ground using a Tissuelyser II bead mill (Eppendorf, Hamburg, Germany). Genomic DNA was extracted on an LGC Oktopure liquid-handling robot using the sbeadex mini plant kit (LGC Biosearch, Teddington, UK). DNA was quantified using the Qubit BR kit (Invitrogen), and Illumina short-read sequencing libraries were prepared and sequenced at CES on the Illumina NovaSeq 6000 platform with paired-end 150 bp reads.

### Sequence alignment and variant calling

Whole-genome sequencing data from the 537 CanD samples and the haplotype 1 of the MK Ultra genome assembly were used to generate the CanD SNP dataset. Raw sequencing data from the 537 samples were clipped and filtered to remove Illumina adapters, poor quality bases, and short (<36 bp) reads using Trimmomatic v0.36^32^. The filtered reads were aligned to the reference genome using Next-GenMap v.0.5.3^33^ with default parameters. The resulting BAM files were concatenated, sorted, and duplicate-marked with samtools v0.1.19^34,35^. We performed SNP calling following best practices of Genome Analysis Toolkit v4.1.4.1 (GATK)^36^. For each sample, a G.VCF file was produced with the GATK ‘HaplotypeCaller’ with the parameter “--heterozygosity 0.01”. After individual variant calling, all samples were jointly genotyped using GATK’s ‘GenomicsDBImport’ and ‘GenotypeGVCFs’. To reduce computational time, the 10 chromosomes in haplotype 1 of the MK Ultra reference genome were divided into 1 Mbp regions for parallel computation. The VCF chunks were then gathered by chromosome using ‘GatherVcfs’. The 20 samples with the highest sequencing depth were selected to produce a “gold set” using the following parameters: mapping quality > 50.0, missing rate < 10%, -1.0 < strand odds ratio < 1.0, minor allele frequency > 0.25, excess heterozygosity < 10.0, -1.0 < BaseQRankSum < 1.0, depth within one standard deviation from the mean and ExcessHet z-score > -4.5. The raw set of all variants was first filtered to remove sites with extreme heterozygosity (ExcessHet z-score < -4.5), and the gold set was then applied against this filtered set of variants to produce recalibration models using ‘VariantRecalibrator’. Variants in the 90% tranche were selected using ‘ApplyVQSR’ and subsequently filtered using ‘SelectVariants’ to retain only bi-allelic SNPs with minor allele frequency > 0.01 and genotyping rate > 90%.

We also generated another SNP dataset including sequencing data from our 537 CanD samples as well as 109 samples from Ren *et al*.^11^, based on the cs10 reference genome of *C. sativa*^6^. The raw sequencing data from the additional 109 samples from Ren *et al*.^11^ was clipped and filtered using the same software and parameters mentioned above. The filtered reads of each of the 646 samples were aligned to the cs10 reference genome using Next-GenMap v.0.5.3 with default parameters. Variant calling was performed using the same GATK pipeline as above. Variants in the 90% tranche were selected using ‘ApplyVQSR’, and bi-allelic SNPs were retained using ‘SelectVariants’. No minor allele frequency or genotyping rate filters were applied.

### Principal component analysis and genetic kinship matrix

We ran principal component analysis (PCA) using the R package “SNPRelate”^37^ on all high-quality SNPs to examine relationships among samples.

Pairwise kinship among the 537 CanD samples was estimated from the variant dataset using the PC-Relate framework in R^38^. SNPs were first LD-pruned using SNPRelate with a correlation-based pruning method in 10 Mb sliding windows and an LD threshold equivalent to r^2^ = 0.1, retaining 41,311 approximately independent markers variants. Final ancestry-adjusted kinship coefficients were then calculated with PC-Relate. Initial relatedness was estimated using the SNPRelate KING algorithm. We then used two sequential iterations of PC-AiR and PC-Relate. In iteration 1, KING-based kinship estimates were used by PC-AiR to identify related and unrelated individuals using a kinship threshold of 0.0884, and the resulting ancestry PCs were used in PC-Relate. In iteration 2, the kinship matrix from the first PC-Relate run was used as input to PC-AiR, followed by a final PC-Relate analysis to obtain ancestry-adjusted kinship coefficients.

### Data Records

This study contributes a chromosome-level haplotype-resolved genome assembly of *C. sativa* along with gene annotations, as well as new FASTQ datasets and a new population SNP dataset of 537 cultivated lines. Per-sample metadata are provided in Supplementary Table S1. The genome assembly and annotations are available at NCBI and on GitHub (annotations, https://github.com/rieseberglab/MK_Ultra-CanD). Raw sequencing reads (FASTQ) are available at NCBI. Population VCF comprising about 8.35 million SNPs across 537 cannabis samples are deposited at the EVA. The data will be made publicly available upon publication of the manuscript.

### Technical validation

#### Genome sequencing and assembly

A total of 34.2 Gbp of HiFi data, consisting of 1.68 million reads, were generated for MK Ultra. The average length of HiFi reads was 20,353.62 bp and read length N50 was 20,454 bp with a maximum length of 50,548 bp. For Hi-C sequencing, 110.24 Gbp of high-quality data with a Q30 ratio of 90.77% were obtained. The haplotype 1 assembly of MK Ultra consisted of 717 contigs with a total length of 771.22 Mbp and a contig N50 value of 5.34 Mbp, and the haplotype 2 consisted of 390 contigs with a total length of 765.654 Mbp and a N50 of 7.41 Mbp. The total lengths are close to the genome size of the female cannabis genome (818 Mbp)^39^. We identified 97.8% complete (C) eudicot conserved single-copy orthologs in the primary assemblies, including 95.1% single-copy (S) and 2.7% duplicated (D) genes, with 0.3% fragmented (F) and 1.9% missing (M) genes (n = 2326). Using Hi-C data, contigs representing 95.4% of the haplotype 1 assembly and 97.0% of the haplotype 2 assembly were successfully anchored to 20 pseudo-molecules, corresponding to the 10 pairs of diploid chromosomes of *C. sativa* (2n = 2x = 20). The N50 of the final assembly was 78.591 Mbp and 78.495 Mbp for haplotype 1 and haplotype 2, respectively. The two haplotypes demonstrated high colinearity with a small number of structural variants such as inversions (Fig. 1). The Hi-C interaction heatmaps are presented in Fig. 2. The completeness of the BUSCO assessment remained high (97.8% and 97.6% for haplotype 1 and haplotype 2, respectively) after Hi-C scaffolding, and the BUSCO scores of predicted gene sequences for the two haplotypes were 97.8% and 97.6%, respectively, indicating a high annotation quality (Table 1). These scores are comparable to 97% and 97.8% achieved by other publicly available cannabis genomes^7,9^. By aligning HiFi reads to each haplotype, we achieved read mapping rates of 99.99% for both haplotype 1 and haplotype 2. After evaluated by Flagger, a total of 0.21% (haplotype 1) and 0.34% (haplotype 2) of the final assembly was soft-masked.

**Table 1.** Statistics summarizing genome annotation.

|  | **MK_ultra_Hap1** | **MK_ultra_Hap2** |
|---|---|---|
| Total repeats (%) | 80.56 | 80.55 |
| Transposable elements (%) | 77.7 | 78.06 |
| LTR retrotransposons (%) | 54.43 | 53.55 |
| *Gypsy* (%) | 21.37 | 20.75 |
| *Copia* (%) | 30.59 | 30.12 |
| DNA transposons (%) | 3.43 | 2.27 |
| Unclassified repeats (%) | 15.76 | 17.49 |
| Tandem repeats (%) | 0.97 | 0.96 |
| Number of protein-coding genes | 22,480 | 22,394 |
| Number of genes on pseudochromosomes | 22,308 | 22,272 |
| BUSCO completeness of annotation (%) | 98.6 | 98.5 |
| Single-copy BUSCOs (%) | 83.1 | 83.8 |
| Duplicated BUSCOs (%) | 15.4 | 14.7 |
| Fragmented BUSCOs (%) | 0.1 | 0.2 |
| Missing BUSCOs (%) | 1.3 | 1.3 |

**Fig 1.**
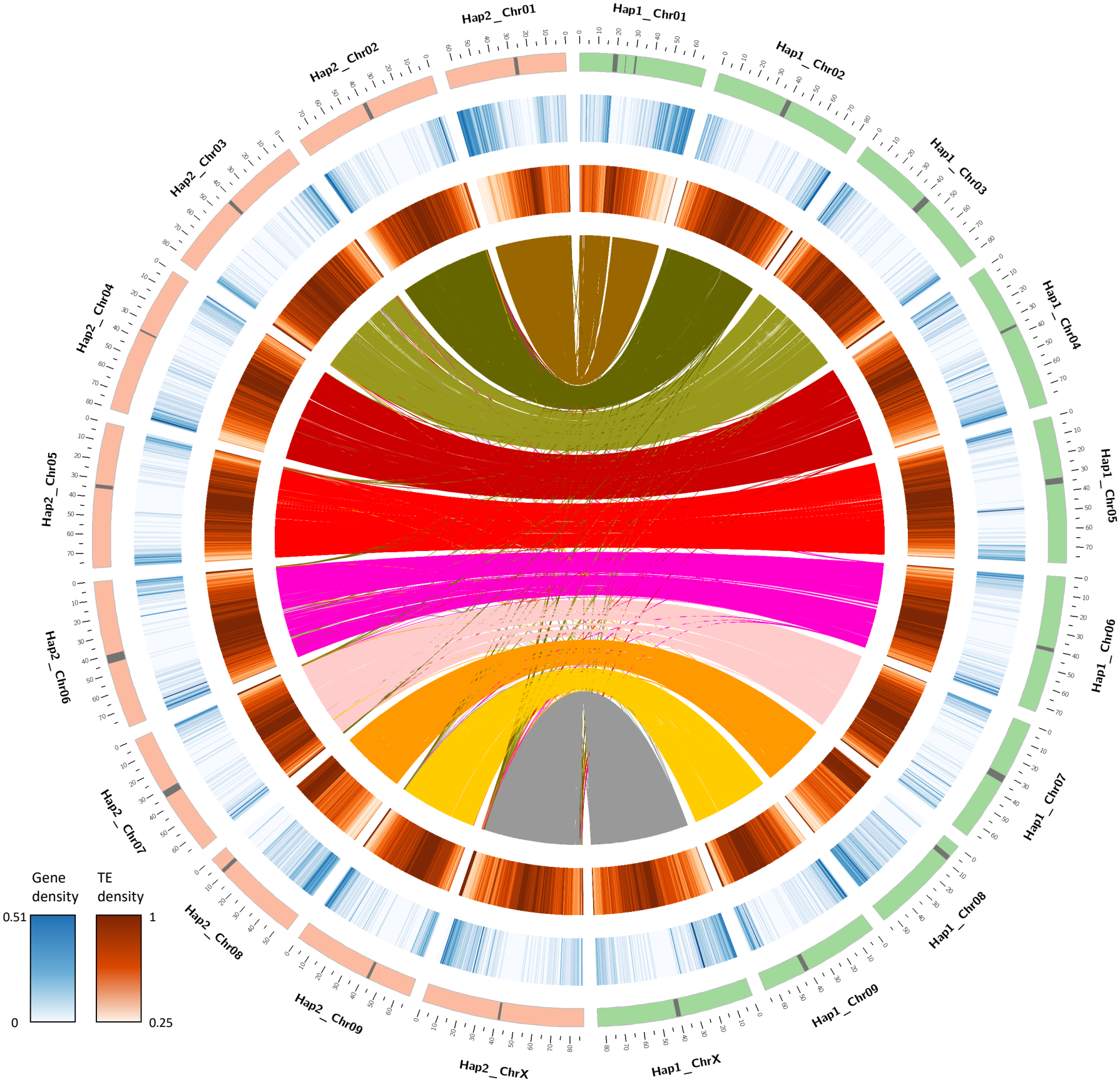
Genomic characteristics of MK Ultra genome assembly. From outer to inner rings: chromosome ideogram of haplotype 1 and haplotype 2, gene density (blue), transposable element (TE) density (orange). Collinear regions between the two haplotypes are connected by ribbons colored by the chromosomes in haplotype 1. Locations of centromeres are shaped in grey on the chromosome ideogram. Gene density and TE density are calculated in windows of 500 kbp.

**Fig 2.**
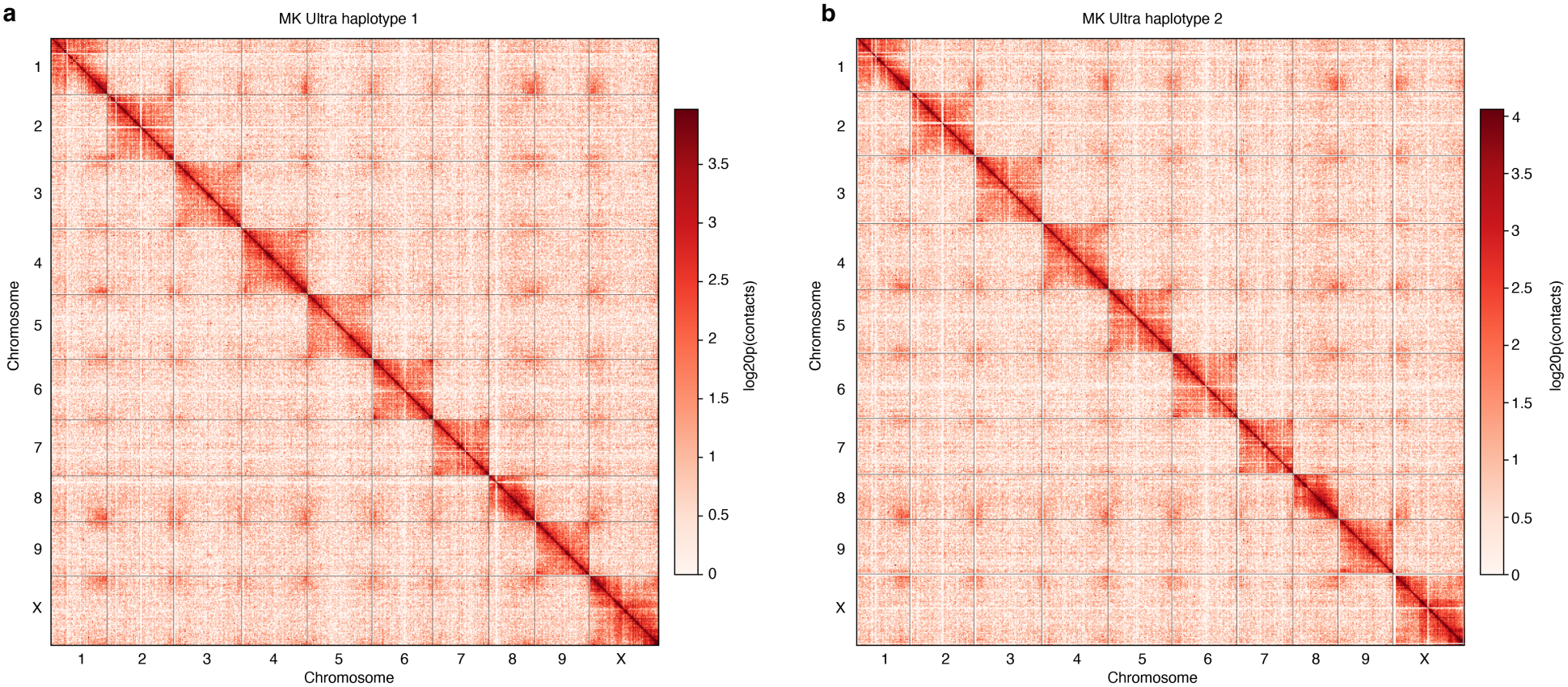
Hi-C interaction heatmaps for haplotype 1 (**a**) and haplotype 2 (**b**) of MK Ultra genome assembly. The contigs were anchored to 10 pseudo-molecules in each haplotype, corresponding to the 10 chromosomes of cannabis.

#### Genome annotation

Repetitive sequence annotation revealed that 80.56% and 80.55% of the MK Ultra haplotype assemblies consisted of repetitive elements for haplotypes 1 and 2, respectively (Table 1). Transposable elements (TEs) accounted for the majority of repetitive sequences, representing 77.70% and 78.06% of the two haplotypes. Long terminal repeat (LTR) retrotransposons were the predominant TE class, occupying 54.43% of haplotype 1 and 53.55% of haplotype 2. Among LTR elements, *Copia* and *Gypsy* retrotransposons accounted for 30.59% and 21.37% of haplotype 1 and 30.12% and 20.75% of haplotype 2, respectively. DNA transposons represented a much smaller fraction of the genome, accounting for 3.43% and 2.27% of haplotype 1 and haplotype 2, respectively. Gene annotation identified 22,480 and 22,394 protein-coding genes in the two MK Ultra haplotypes. The majority of predicted genes were anchored to chromosome-scale pseudomolecules, with 22,308 genes in haplotype 1 and 22,272 genes in haplotype 2 assigned to assembled chromosomes. Annotation completeness was assessed using the eudicotyledons_odb12 BUSCO dataset, yielding completeness scores of 98.6% and 98.5% for haplotype 1 and haplotype 2, respectively. Most BUSCOs were present as single-copy genes (83.1–83.8%), while duplicated BUSCOs accounted for 14.7–15.4%. Fragmented and missing BUSCOs collectively represented less than 1.5% of the total BUSCO set, indicating a highly complete and accurate gene annotation. The highly consistent repeat composition, gene content, and BUSCO completeness between the two haplotypes demonstrate the high quality and completeness of both genome assemblies and annotations. The locations of the annotated centromeres are consistent with those of other previously reported cannabis genome^9^, with chromosome 8 being acrocentric and the other chromosomes being metacentric, and correspond to regions of high TE density (Fig. 1).

#### Quality control of sequencing data

For each of the 537 CanD samples, we obtained 41.6 to 459 million unfiltered reads, and 6.24 to 68.9 Gbp of sequencing data, corresponding to an average sequencing depth of 7.63× to 84.2× (Fig. 3a-c, Supplementary Table S4). For all samples, the average GC content varied from 33% to 38%. Phred quality score of Q20 (sequencing error rate < 0.01) was achieved by 99.89-99.99% of bases, and of Q30 (sequencing error rate < 0.001) for 94.31-97.95%, indicating the high base calling accuracy (Fig. 3d,f-g, Supplementary Table S4). The mapping rate of 537 CanD samples against the cs10 reference genome ranges from 95.79% to 96.76%, with an average of 96.44%, and mapping rate against haplotype 1 of MK Ultra reference genome ranges from 93.7% to 96.2%, with an average of 95.3% and mapped depth mostly exceeding 20× (Fig. 3e,h-i, Supplementary Table S4), indicating low contamination rate and high-quality read alignment.

**Fig 3.**
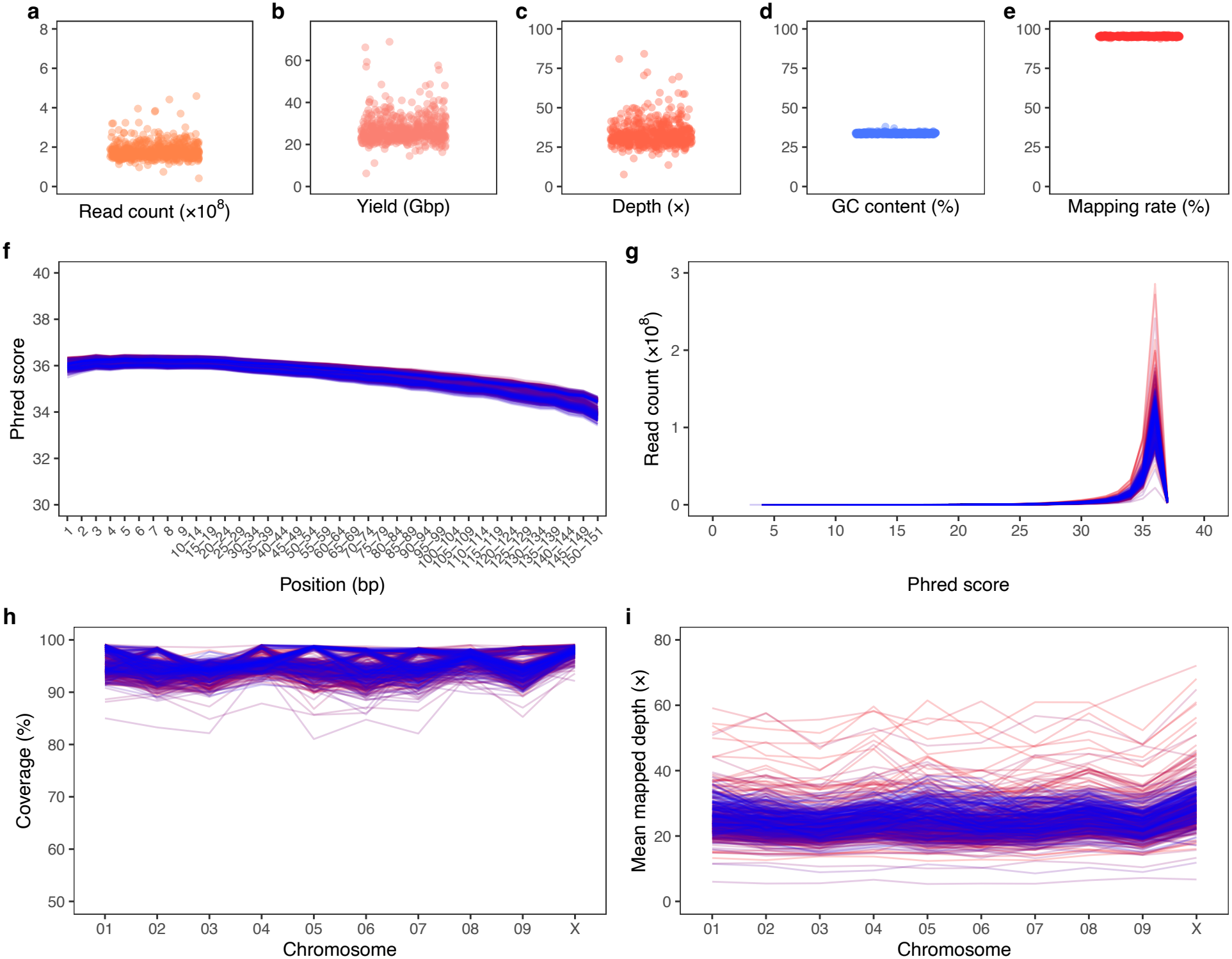
Statistics of sequencing data and read alignment of 537 CanD samples. The total number of sequencing reads (**a**), sequencing yield (**b**), depth (**c**), GC content (**d**), and mapping rate (**e**) of the raw sequencing data. (**f**) Distribution of average per-base sequence quality in 150bp reads. (**g**) Distribution of per-sequence quality score of the samples. (**h**) The genome coverage of sequencing reads across the 10 chromosomes of the MK Ultra haplotype 1. (**i**) The mean mapped depth of sequencing reads across the 10 chromosomes of the MK Ultra haplotype 1.

#### Quality control of SNP data

Joint calling across all 537 CanD samples on MK Ultra haplotype 1 yielded 30,722,006 SNPs and 7,764,386 short indels (<50 bp). To ensure high-confidence genotypes and minimize false positives, we performed Variant Quality Score Recalibration (VQSR) in GATK by using the top 20 samples with the highest sequencing depth as training set. A series of variant annotations, including allele number (AN), allele frequency (AF), mapping quality (MQ), strand odds ratio (SOR), excess heterozygosity (ExcessHet), mapping quality rank sum test (MQRankSum), and approximate read depth (DP) were considered for VQSR. We also performed hard filtration in GATK to retain bi-allelic SNPs with minor allele frequency > 0.01 and genotyping rate > 90%. A final 8,346,014 high-quality bi-allelic SNPs were retained. Joint calling across 537 CanD samples and 109 samples from Ren *et al*.^11^ on cs10 reference genome yielded a final 16,109,731 high-quality bi-allelic SNPs.

#### Population structure and genetic kinship of samples

The genetic structure of the 537 CanD samples was investigated through PCA on 8.35 million filtered high-quality SNPs (Fig. 4). The PCA using the 537 CanD samples and 109 previously sequenced samples, representing the broader diversity of cannabis, confirms a clear differentiation between hemp-type and drug-type genotypes, which is consistent with previous findings^11^. Those results also show that the CanD panel is a good representation of the known diversity of drug-type cannabis and considerably expands on what has been previously reported. The PCA of the 537 CanD samples confirms previous observation of a lack of discrete clusters associated with chemotype^11^ and further highlights the well-known issue of inconsistent commercial naming of cannabis cultivars, with several identically-named cultivars (e.g., Blue Dream, Fig. 4a) having very different genetic makeup.

**Fig 4.**
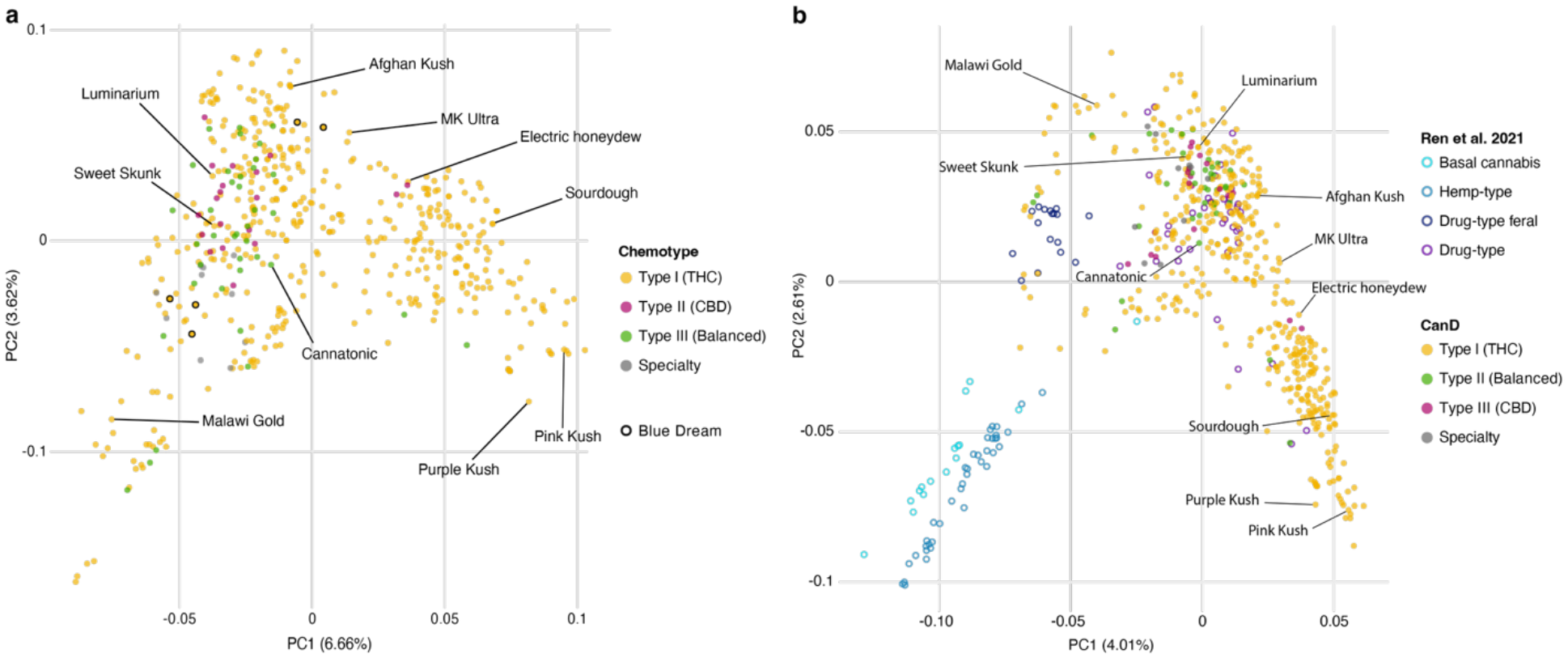
PCA of cannabis samples. (**a**) PCA of whole-genome sequencing data from 537 CanD samples based on the new MK Ultra genome haplotype 1; chemotypes, as well as the name of a few representative cultivars, are reported. Mislabelling is a common problem with cannabis cultivars; the CanD panel includes five individuals labelled as cultivar Blue Dream, sourced from different producers, which belong to at least two very different genetic clusters (black circles). (**b**) PCA for the 537 CanD samples (dots) as well as 109 samples from Ren *et al*.^11^ (circles), based on the cs10 reference genome assembly. Assignment of samples follows Ren *et al*.^11^ for individuals included in that study, and chemotype information for the CanD panel.

Consistent with the PCA results, in the kinship matrix of the 537 CanD genotypes, multiple individuals labelled as Blue Dream show variable degrees of kinship, suggesting that they represent three distinct groups (Fig. 5). By contrast, three individuals labelled as “Malawi” are closely related. No pair of individuals has kinship values higher than 0.39, confirming that no clones are present in the CanD population. As expected, progeny of the same crosses and material from the same breeding program show higher levels of kinship, as do several individuals sharing one of their parents (e.g., Amnesia, Fig. 5).

**Fig 5.**
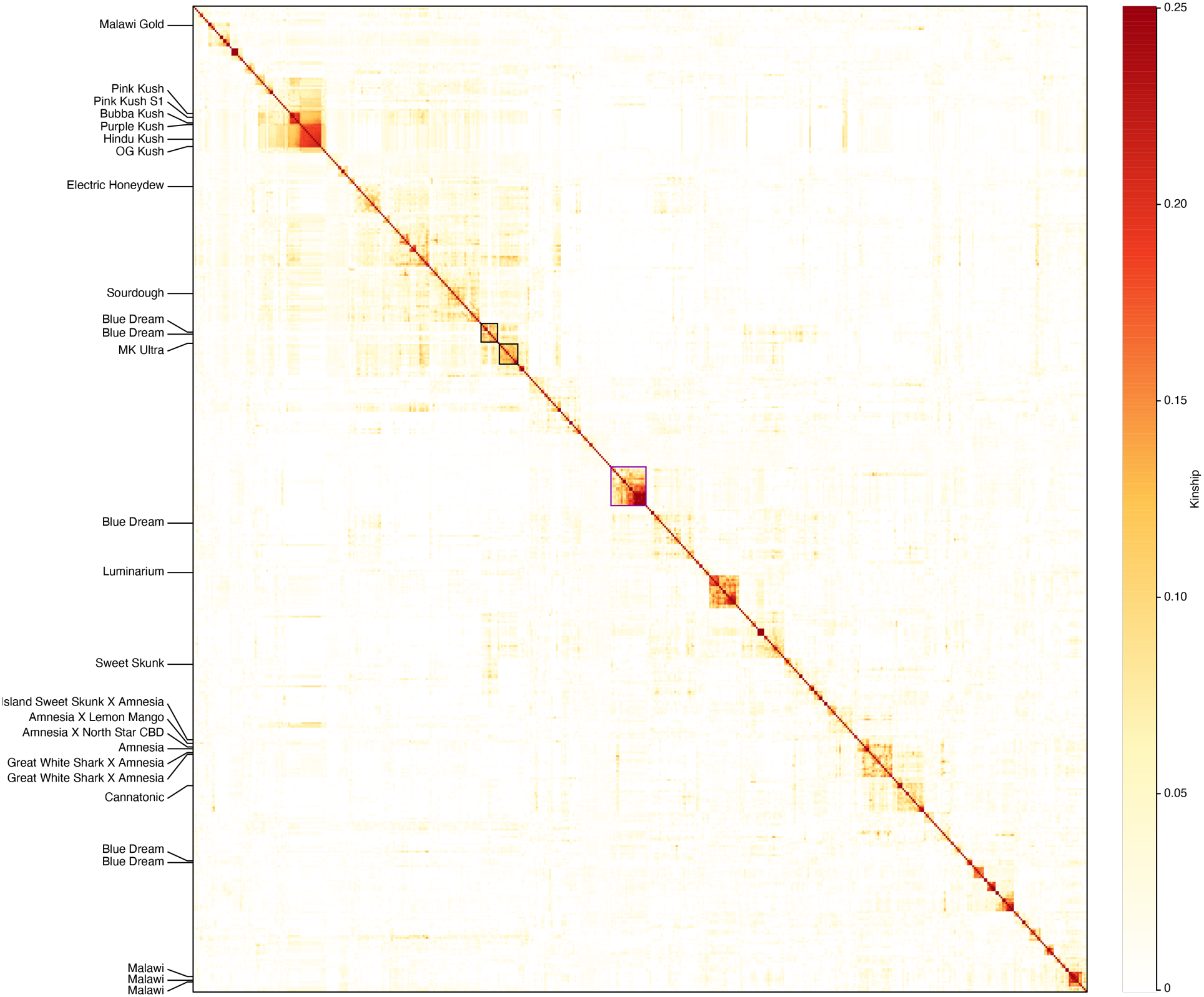
Kinship matrix for the 537 CanD genotypes. Several representative genotypes are highlighted, including the cultivars reported in Fig. 4. Progeny of the same crosses (black squares) and material from the same breeding program (purple square) are highlighted.

## Data availability

The genome assembly of MK Ultra is available at NCBI. Long-read Nanopore transcriptome data of MK Ultra generated by this study is deposited at NCBI (Supplementary Table S3). The genome annotations of the MK Ultra genome assembly are available on GitHub (https://github.com/rieseberglab/MK_ultra-CanD). The genome re-sequencing data are deposited at NCBI. The SNP data set is deposited at the EVA. The data will be made publicly available upon publication of the manuscript.

## Code availability

All genomic analyses were conducted using standard bioinformatic tools on a Linux operating system. The software, codes and parameters for the analyses are available on GitHub (https://github.com/rieseberglab/MK_Ultra-CanD).

## Acknowledgements

This work was supported by a Genome Canada GAPP grant (188-POT) to M.T., L.H.R. and Aurora Cannabis Inc. Luminarium, Farm Gas, Sourdough, Electric Honeydew, and Critical Diesel are plant variety genotype names and trademarks that are owned and/or used by Aurora Cannabis Inc. and its group of companies (collectively, “Aurora”).

## Author contributions

M.T., L.H.R., and J.C. conceived and supervised the study. M.T. and N.B. contributed to data generation. K.H., M.J., D.B., J.W., C.E., J.M.L.-G., C.G., and K.L. analyzed the data. I.G. contributed samples. K.H. and M.T. drafted the manuscript and interpreted the data. All the authors read and approved the manuscript.

