## Supplementary Table for "A diploid genome assembly and whole-genome sequencing of a 537-strong diversity panel for drug-type cannabis (*Cannabis sativa* L.)"

**Supplementary Table S1. Sample information of CanD panel.**

See attached document Supplementary Table S1.xlsx

**Supplementary Table S2. Publicly available small RNA-seq datasets used for genome annotation.**

| **SRA Experiment Accession (SRX)** | **SRA Run Accession (SRR)** |
| --- | --- |
| SRX7280575 | SRR10600884 |
| SRX7280574 | SRR10600885 |
| SRX7280573 | SRR10600886 |
| SRX7280572 | SRR10600887 |
| SRX7280571 | SRR10600888 |
| SRX7280570 | SRR10600889 |
| SRX7280569 | SRR10600890 |
| SRX7280568 | SRR10600891 |
| SRX7280567 | SRR10600892 |
| SRX7280566 | SRR10600893 |
| SRX7280565 | SRR10600894 |
| SRX7280564 | SRR10600895 |
| SRX7280558 | SRR10600901 |
| SRX7280552 | SRR10600907 |
| SRX7280545 | SRR10600914 |
| SRX7280539 | SRR10600920 |
| SRX7280527 | SRR10600932 |
| SRX7280525 | SRR10600934 |
| SRX7280519 | SRR10600940 |
| SRX7280515 | SRR10600944 |
| SRX10692240 | SRR14338326 |
| SRX10692237 | SRR14338329 |
| SRX17319162 | SRR21312600 |
| SRX17887359 | SRR21901304 |
| SRX17887358 | SRR21901305 |
| SRX17887357 | SRR21901306 |
| SRX17887356 | SRR21901307 |
| SRX100624 | SRR351932 |
| SRX100625 | SRR351933 |
| SRX100737 | SRR352195 |
| SRX100738 | SRR352196 |
| SRX100739 | SRR352198 |
| SRX100740 | SRR352200 |
| SRX100742 | SRR352201 |
| SRX100744 | SRR352202 |

**Supplementary Table S3. Long-read Nanopore RNA sequencing datasets generated in this study and used for genome annotation.**

| **Cultivar** | **Tissue/Condition** | **Nanopore RNA-seq dataset** | **SRA Run Accession (SRR)** |
| --- | --- | --- | --- |
| MKultra | Female flower buds | MKultra_female_flower_buds_FAQ04738_BP06_full.fastq.gz | SRR41314310 |
| MKultra | Jasmonate-treated leaves | MKultra_jasmonate_treated_FAQ20806_BP09_full.fastq.gz | SRR41314309 |
| MKultra | Male flower buds | MKultra_male_flower_buds_FAQ04738_BP07_full.fastq.gz | SRR41314307 |
| MKultra | Mature female flower | MKultra_mature_female_flower_FAQ20806_BP08_full.fastq.gz | SRR41314306 |
| MKultra | Mature leaves | MKultra_mature_leaves_FAQ04738_BP02_full.fastq.gz | SRR41314305 |
| MKultra | Roots | MKultra_roots_FAQ04738_BP05_full.fastq.gz | SRR41314304 |
| MKultra | Salicylate-treated leaves | MKultra_salicylate_treated_FAQ20806_BP10_full.fastq.gz | SRR41314303 |
| MKultra | Shoot apex | MKultra_shoot_apex_FAQ04738_BP04_full.fastq.gz | SRR41314302 |
| MKultra | Stem | MKultra_stem_FAQ04738_BP03_full.fastq.gz | SRR41314301 |
| MKultra | Sugar leaves | MKultra_sugar_leaves_FAQ20806_BP11_full.fastq.gz | SRR41314300 |
| MKultra | Young leaves | MKultra_young_leaves_FAQ04738_BP01_full.fastq.gz | SRR41314308 |

**Supplementary Table S4. Sequencing data statistics of 537 CanD samples.**

|  | **Average** | **Minimum** | **Maximum** |
| --- | --- | --- | --- |
| Read count | 181.52 M | 41.62 M | 459.14 M |
| Yield | 27.23 Gbp | 6.24 Gbp | 68.87 Gbp |
| Sequencing depth | 33.29× | 7.63× | 84.20× |
| GC content | 33.8% | 33% | 38% |
| Per sequence Phred score | 23.07 | 3 | 37 |
| Mapping rate | 95.32% | 93.72% | 96.24% |
| Genome coverage | 95.25% | 81.03% | 99.15% |
